# Disulfide Bonds Govern the Conformational Landscape of Proinsulin: Metadynamics of Wild-Type and MIDY Variants

**DOI:** 10.64898/2026.11.27.769796

**Authors:** Srivastav Ranganathan, Lara Waldrop, Kathigna Panchal, Anoop Arunagiri

## Abstract

Proinsulin folding depends on three native disulfide bonds, yet the conformational ensemble that precedes their formation, the nascent polypeptide chain, is difficult to isolate experimentally. Mutations causing mutant *INS* gene-induced diabetes of youth (MIDY) are known to retain misfolded proinsulin in the endoplasmic reticulum. However, how a single substitution translates into aberrant disulfide capture remains unresolved at atomic resolution. In this study, we used well-tempered metadynamics to compare wild-type proinsulin with seven MIDY variants in their fully reduced (delCys) and partially reduced disulfide form. Removing the disulfides exposes a spectrum of mutation-specific conformational tendencies that are not observed in the disulfide-bonded forms. In the reduced ensemble the B-chain–A-chain contact core is disrupted in every variant: The B-chain N-terminal segment loses its A-chain partners in five of seven MIDY variants under study. Furthermore, native-disulfide cysteine proximity separates the variants far more sharply than free-energy well depth. The simulations with Keep variants reveal that each disulfide constraint reshapes the geometry available to the others, with the intra-A-chain bond alone leaving the remaining pairs least able to react. Overall, MIDY mutations influence the conformational space of proinsulin even before the disulfide bonds are in place, and significantly influences the ability of the native disulfide bonds to form.

## Introduction

Insulin biosynthesis begins with translation of preproinsulin and its co-translational translocation into the endoplasmic reticulum (ER), where signal-peptide cleavage yields proinsulin^1,2^. Native proinsulin contains three disulfide bonds: two inter-chain bonds linking the B- and A-chains, Cys7–Cys72 (B7–A7) and Cys19–Cys85 (B19–A20), and one intra-A-chain bond, Cys71–Cys76 (A6–A11). Together, these bonds tether the B-chain central helix to the A-chain helices across the C-peptide and stabilize the two-helix insulin core^3,4^. Since proinsulin contains several cysteines, disulfide bond formation may be a rate-limiting and error-prone step in proinsulin maturation. Previous refolding studies of insulin and proinsulin have identified the B19–A20 disulfide bond as the only single-disulfide intermediate to accumulate detectably. NMR analysis of single-disulfide peptide models showed that this bond, together with the nascent B9–B19 and A12–A20 helices, constitutes the folding nucleus of the insulin superfamily^3,5,6^. Refolding assays of proinsulin placed the three bonds in the order B19–A20, B7–A7, and A6–A11, with loss of B19–A20 most disruptive and loss of A6–A11 least disruptive^7^.

Studies in pancreatic β-cell models using bioengineered proinsulins (which can form only a subset of the native bonds) showed that B19–A20 preferentially initiates B-chain to A-chain pairing^8,9^. These studies also suggest that only two inter-chain bonds are required for ER export. A double mutant without the “A6/A11” link trafficks essentially normally^8,9^. B19–A20 formation was detectable under basal cellular conditions, whereas B7–A7 formation was strongly favored only in a more oxidizing ER environment. The two inter-chain bonds in proinsulin form cooperatively and are reported to be sufficient for ER export. In contrast, β-cell studies have also identified recurrent non-native intramolecular pairings, including A11–A20, A7–A20, and B19–A11, that compete with productive B19–A20 formation^8^. These studies suggest that conformational fluctuations due to sequence-level changes could leave the protein vulnerable to mispaired disulfide bonds, leading to loss of function.

Missense mutations throughout the *INS* coding sequence cause Mutant *INS* gene-induced Diabetes of Youth (MIDY), an autosomal-dominant syndrome in which misfolded proinsulin is retained in the ER. As a result of these mutations, wild-type proinsulin engages in intermolecular disulfide-linked complexes, leading to a dominant-negative block on wild-type export^10–13^. Haataja et al. examined seven MIDY mutants in β-cells and resolved them into two subgroups: 1) mutants whose folding and secretion are rescued in the lose-A6/A11 background: H(B5)D, R(Cpep+2)C, and E(A4)K, and 2) mutants that are not rescued: G(B8)V, Y(B26)C, and L(A16)P. The second group is proposed to obstruct formation of the B19–A20 folding nucleus itself^14^. These experimentally defined groups therefore raise the possibility that mutations to the amino-acid sequence in MIDY variants result in the nascent polypeptide chain populating distinct conformational ensembles compared to the WT. These conformational differences could leave the MIDY variants vulnerable to erroneous disulfide pairing, intermolecular disulfides, and proteostatic dysfunction.

While the phenotypic differences in MIDY mutants have been established experimentally, we still lack an atomistic/molecular account of how point mutations in MIDY can influence aberrant disulfide capture during proinsulin folding. Can point MIDY mutations cause a significant change in the conformational landscape of proinsulin, leading to disruption in the aberrant disulfide-bonding tendencies? Addressing this question requires a bottom-up understanding of how point mutations could alter the conformational landscape at a single-molecule level, before expanding the downstream effects on intermolecular interactions and protein trafficking. In this study, we therefore employ metadynamics to overcome free-energy barriers that limit sampling in conventional equilibrium molecular dynamics. We employ single-molecule simulations to reconstruct the relative stability of conformational states along a physically interpretable collective variable^15,16^. Using the C_α_ radius of gyration (R_g_) to distinguish compact from expanded proinsulin ensembles and to determine how individual MIDY substitutions, in the presence and absence of native disulfide constraints, shift their relative stability. To further compare folding competence between variants, we interpret the free-energy profiles together with hydrogen-bond contact maps, native-pair contact probabilities, secondary-structure content, and Sγ–Sγ distance distributions for cysteine pairs.

In the current study, we compare wild-type proinsulin and seven MIDY variants under three disulfide conditions. DelCys denotes a ‘disulfide-incompetent’ reference state wherein all opportunities for native or non-native disulfide formation are eliminated in the simulations by design. The delCys simulations help us identify how the native polypeptide chain behaves in the absence of disulfide constraints, to help understand the free energy landscape of the nascent polypeptide chain before disulfide bridges are in place. The Keep conditions represent defined one-disulfide intermediates. By comparing these ensembles, we determine how MIDY substitutions and individual native inter-chain disulfide constraints alter access to compact, locally ordered, and native-contact-rich states. We then compare the resulting per-variant signatures with the cell-based MIDY classification of Haataja et al.^14^. Although our fixed-topology simulations do not model thiol–disulfide exchange or oxidation kinetics, they help us identify key differences in the structural ensembles of WT and MIDY proinsulin variants leading to dramatically different disulfide redox chemistry in vivo en route to dysfunction.

## Results

### Disulfide bonds confine the proinsulin landscape, and MIDY variants diverge mainly when the bonds are removed

To understand how point mutations influence the conformational landscape explored by a growing proinsulin polypeptide chain, we performed single-molecule metadynamics simulations (see methods) of WT proinsulin and MIDY mutants in their disulfide-reduced form (delCys). In Figure 1, we plot the free energy profiles of delCys WT and MIDY variants, overlaid with the free energy profiles of the disulfide-bonded forms for comparison.

**Figure 1:**
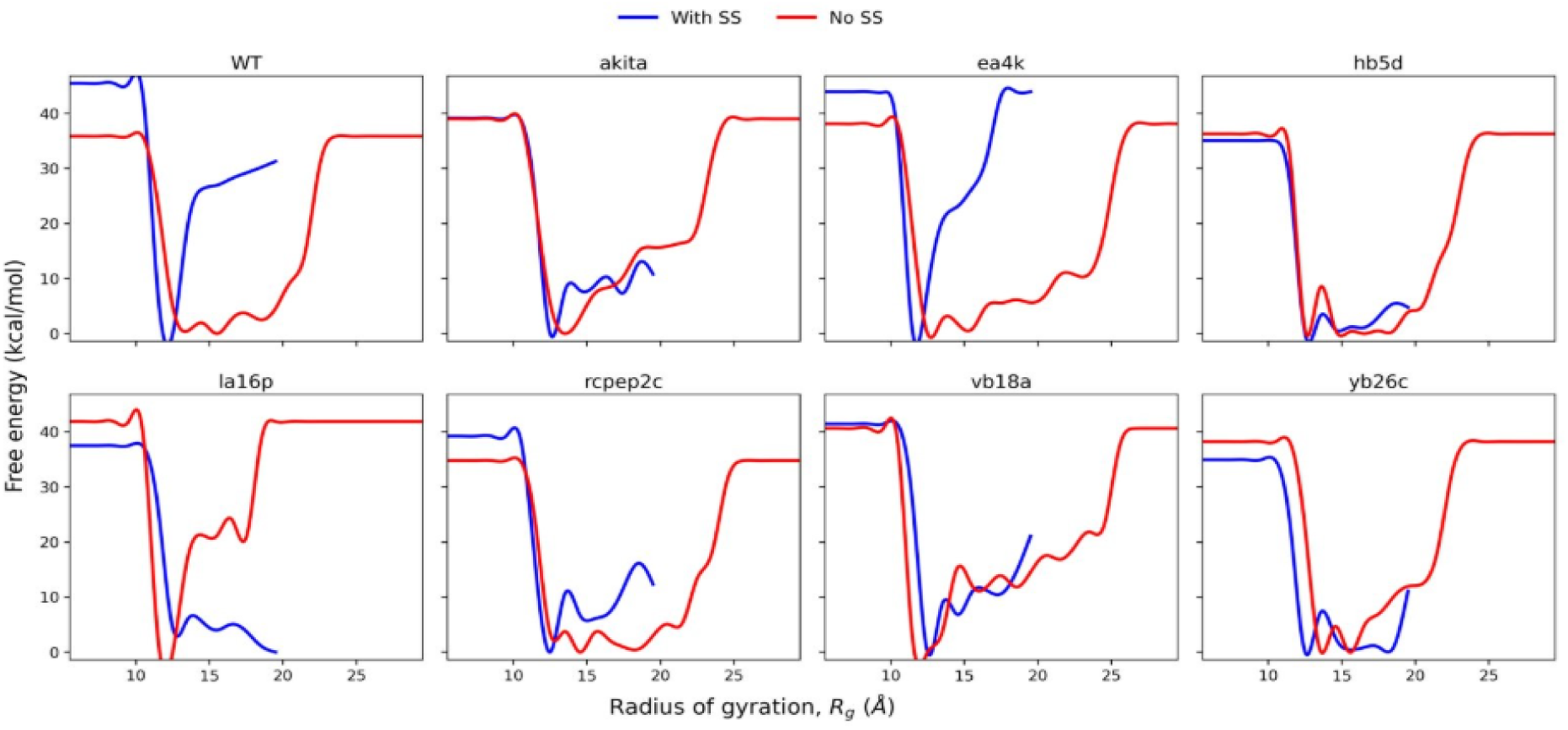
DelCys and With SS free-energy profiles for all variants. Free-energy profiles (kcal mol^−1^) along the Cα radius of gyration *R*_g_ (Å) for WT, *Akita*, E(A4)K, H(B5)D, L(A16)P, R(Cpep+2)C, V(B18)A and Y(B26)C. Blue, all three disulfides intact (With SS); red, all disulfides reduced (DelCys). Profiles are zero-referenced to the global minimum of each system.

Disulfide-bonded WT proinsulin with all three bonds intact populates a single defined minimum at R_g_ ≈ 12 Å, with no accessible open conformations (Figure 1, WT, blue curve). In comparison, abrogation of all the three disulfides (delCys) results in the WT sampling more configurations extending from ~12 to ~20 Å, with several local minima suggesting more accessible open configurations (Figure 1, WT, red curve). The delCys WT chain therefore still reaches compact configurations, but the compact state is one of several states accessed in the disulfide-reduced form. Figure 2 shows representative delCys conformers corresponding to the WT free-energy minimum and the local minima. A similar comparison of the free-energy landscapes of the MIDY mutants reveals that the conformational accessibility of these variants spans a wide range. Differences between delCys and With SS profiles for the same variant are as informative as comparisons to WT.

**Figure 2:**
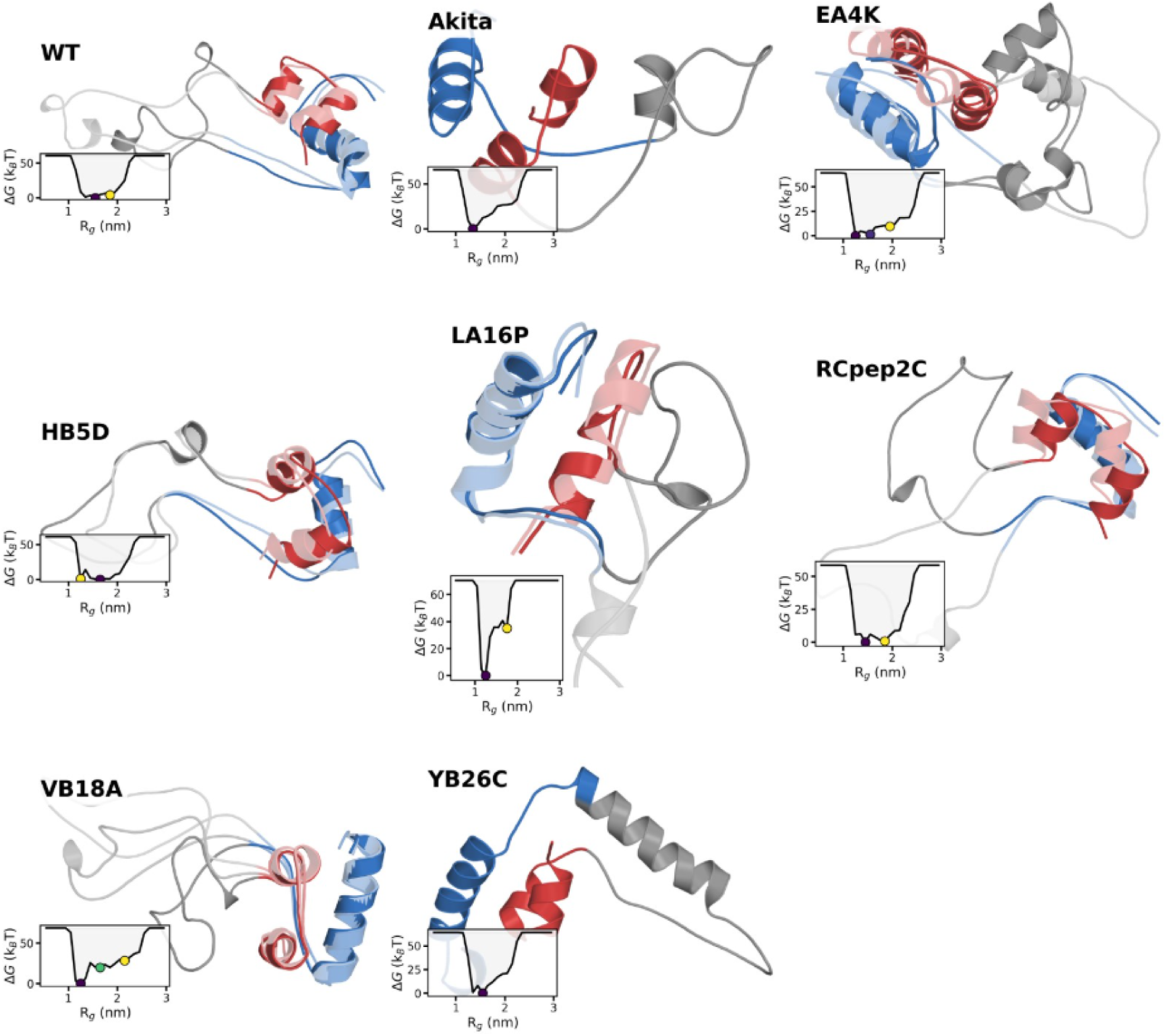
Representative conformers at delCys free-energy minima. Ribbon diagrams of proinsulin conformers drawn from the delCys metadynamics ensemble for WT and all seven MIDY variants. B-chain, blue; A-chain, red; C-peptide, grey. Deeper, more saturated colours indicate the most frequently sampled ensemble at the global minimum; lighter, more transparent renderings are conformers from secondary minima or transition regions. Each panel carries an inset free-energy trace with colored dots marking the *R*_g_ values from which the conformers were drawn (purple, global minimum; yellow, secondary minimum; green, an additional sampled state in V(B18)A).

In *Akita*, the two profiles almost entirely overlap over the compact region, both minimising near 12 Å. Since the C(A7)Y mutation in *Akita* eliminates Cys72, the overlap in the conformational landscape suggests this variant is insensitive to reduction of the remaining bonds. E(A4)K displays a secondary minimum at R_g_ ≈ 14–15 Å in the delCys state with a free energy barrier of ~2 kcal mol−1 above the compact minimum. The disulfide-bonded version of E(A4)K, by contrast, shows a WT-like free energy profile, suggesting that the nascent E(A4)K is prone to more open configurations than WT. However, disulfide bonds suppress excursions to these more open configurations (Figure 1, E(A4K) blue curve vs red curve).

H(B5)D shows a broad, flat delCys well from ~13 to 18 Å that the intact bonds narrow only modestly (Figure 1, H(B5)D red vs blue curves). The disulfide bonds in H(B5)D therefore act mainly by penalising extended states rather than altering the compact minimum.

R(Cpep+2)C displays a compact minimum near 12.5 Å and a broader basin between ~17 and 22 Å. Unlike other variants, conformational complexity in R(Cpep+2)C persists even in its disulfide-bonded form (Figure 1, R(Cpep+2)C, blue curve), where a secondary minimum near 16 Å remains separated by a ~12 kcal mol−1 barrier. In L(A16)P, in the disulfide-bonded form, we observe a marked preference for the compact state, with an inaccessible barrier to access the open region. In contrast, in its delCys form, while the compact state of L(A16)P still exists, the barrier to accessing more open configurations around 15 to 20 Å drops dramatically.

V(B18)A shows a defined minimum in the compact region in its disulfide-bonded form, similar to the WT, along with secondary minima in the open region. However, while the compact minimum is retained in its delCys form, the barrier to accessing the open states is lower, and V(B18)A can access a wider region of the conformational space. Y(B26)C samples a wider region of the conformational space in the presence and absence of the disulfide bonds, suggesting that the sequence change alone significantly destabilizes the conformation of Y(B26)C.

### DelCys MIDY mutants show a re-organization in residue-residue contact maps

To resolve the residue-level changes underlying these differences, we computed residue–residue contact maps for free-energy-minimum structures of the WT and MIDY variants in their delCys forms (Figure 3A to H). In WT (Figure 3A), the contacts that persist at appreciable occupancy are overwhelmingly those between the B-chain and the A-chain; contacts from the C-peptide to either chain are comparatively few. The contact map shows that the insulin moiety retains a recognizable B-chain–A-chain core even without the covalent constraints imposed by the disulfide bonds, while the C-peptide remains largely mobile against it. Among the MIDY mutants, this B-chain–A-chain core is remodeled, and the number of affected contacts varies across variants (Figure 4A). For instance, Y(B26)C shows the largest reduction, losing 34 B-chain–A-chain contacts occupied in WT, while E(A4)K exhibits a WT-like contact map, losing only 5. The profiles for all other variants lie between these two. H(B5)D and L(A16)P lose 19 and 18, respectively, and both *Akita* and R(Cpep+2)C lose 29. L(A16)P forms the largest set of contacts absent from WT: 39 between the C-peptide and the A-chain (Figure 4B), consistent with the additional contact islands visible in its map (Figure 3E).

**Figure 3.**
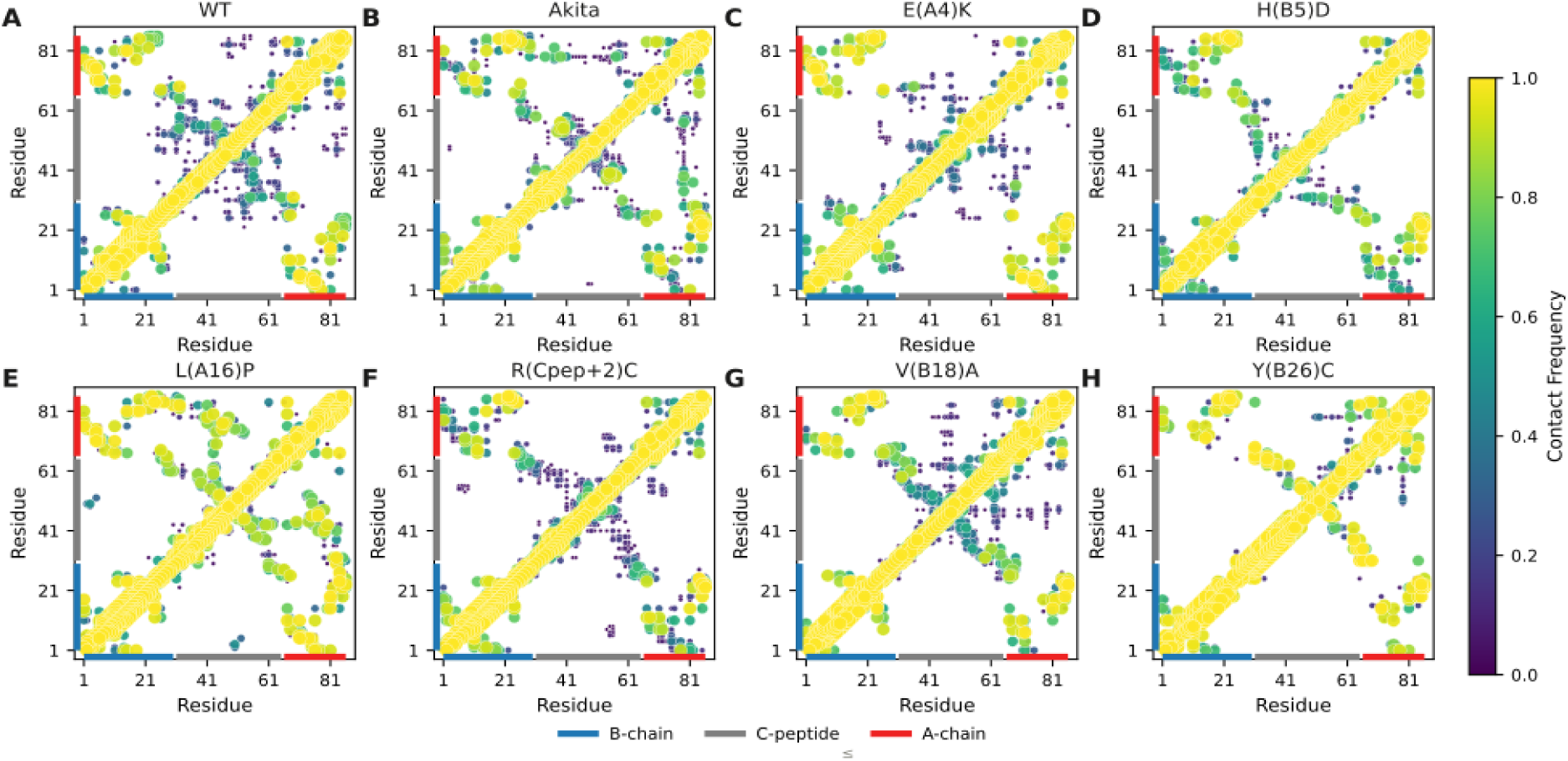
Inter-residue contact maps of the fully reduced (delCys) ensembles. Contact maps for (A) WT, (B) *Akita*, (C) E(A4)K, (D) H(B5)D, (E) L(A16)P, (F) R(Cpep+2)C, (G) V(B18)A and (H) Y(B26)C, each computed over frames within ±1.0 Å of the global free-energy minimum of that system on the Rg coordinate (the compact minimum for WT). A residue pair is in contact when its closest heavy-atom separation is ≤ 4.5 Å, and marker area and colour both encode the fraction of minimum-ensemble frames in which the contact is present. Coloured bars along the axes mark the B-chain (residues 1–30, blue), the C-peptide region (31–65, grey) and the A-chain (66–86, red). Maps are symmetric about the diagonal.

**Figure 4:**
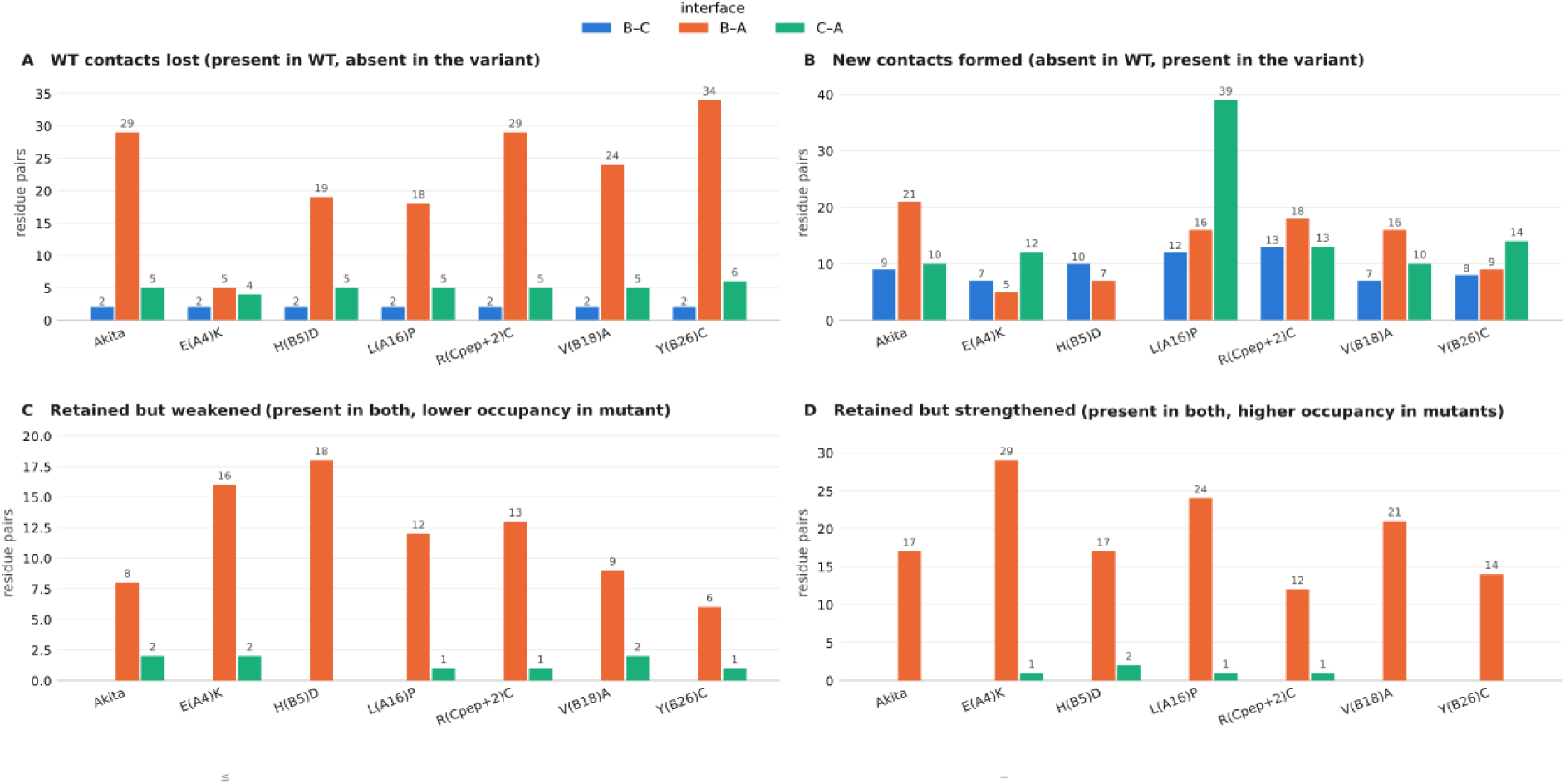
Fate of inter-chain contacts in the MIDY variants relative to wild-type. A contact is counted as present when its occupancy in the minimum ensemble reaches 30%. Against that definition the four panels partition every inter-chain residue pair present in at least one of the two ensembles: (A) pairs present in delCys WT and absent in the variant, (B) pairs absent in WT and present in the variant, (C) pairs present in both with lower occupancy in the variant, and (D) pairs present in both with higher occupancy. Bars are grouped by interface: B-chain–C-peptide (blue), B-chain–A-chain (orange) and C-peptide–A-chain (green). Intra-chain contacts and pairs separated by fewer than three residues in sequence are excluded throughout. Counts are residue pairs, not atoms.

Additionally, every variant loses a comparable number of B-chain–C-peptide contacts and C-peptide–A-chain contacts (Figure 4A). In contrast, no B-chain–C-peptide contact is retained in both ensembles at measurable occupancy (Figure 4C, D). This interface is either absent or newly formed, never merely weakened. By contrast, the B-chain–A-chain interface supports change in both directions in every variant. We observe that between 6 and 18 B-chain-A-chain contacts weaken while around 12 and 29 strengthen (Figure 4C, D). Therefore, the core is redistributed rather than simply dissolved. E(A4)K again stands apart, strengthening 29 retained contacts, more than any other variant. New contacts absent from WT appear at all three interfaces (Figure 4B), most abundantly at the C-peptide–A-chain interface in L(A16)P and at the B-chain–A-chain interface in *Akita* and R(Cpep+2)C.

Resolving these changes to individual residue pairs (Figures S1 and S2) highlights the key interactions that are lost or gained in the MIDY mutants. The contacts that vanish outright are dominated by a single region: the B-chain N-terminal segment packing against the A-chain (Figure S1). His5 loses its A-chain partners in five of the seven variants — His5–Ser74 in *Akita*, H(B5)D, R(Cpep+2)C, V(B18)A and Y(B26)C, accompanied by His5–Cys71, His5–Ile75 and His5–Cys72 in the more severely affected systems. Similarly, Asn3–Ser77, Gln4–Cys76 and Leu11–Val68 are each lost in three or four variants. The single C-peptide–A-chain contact lost in five of seven variants is Arg32–Glu69. These pairs sit in the hydrophobic interface that the B7–A7 and B19–A20 disulfides normally staple, which is the same interface whose cysteine pairs are least competent in the reduced state.

Interestingly, the contacts gained an outright cluster instead near the B-chain/C-peptide junction, where residues 25–30 acquire partners in residues 31–36. This is most pronounced in Y(B26)C, which gains eight such contacts. The newly gained contacts, owing to their short sequence separation are more local rearrangements at the junction rather than a compensatory long-range interface. The graded changes (Figure S2) follow the same pattern at lower amplitude, with E(A4)K and L(A16)P showing the largest sets of strengthened B-chain–A-chain contacts. Loss of the B-chain–A-chain packing in the delCys form of MIDY mutants indicates that these mutations destabilize the pre-oxidation conformations themselves, not just the stability of the finished fold.

### Native-pair geometry in the reduced state separates the variants more sharply than the landscapes

The free-energy profiles and contact maps of WT and MIDY mutants in their delCys forms suggest that MIDY variants sample a vastly different conformational space than WT. These results suggest that the mutations may affect more than mere destabilization of the folded state after disulfide bonds have formed. Rather, the mutations could vastly alter the ability of the newly formed chains to form the correct disulfide bonds. To test whether MIDY mutations alter the ability of the correct cysteine pairs to come together to form disulfide bonds, we measure the distribution of Sγ–Sγ distances between the three pairs of cysteines in the delCys free-energy-minimum configurations. In Figure 5, we plot Sγ–Sγ distance distributions for WT and MIDY mutants (Figure 5A to H) in the delCys state pair by pair. In Figure 5I, we compare the probability of the cysteine pair being within disulfide-competent distances in the delCys conformational ensemble.

**Figure 5:**
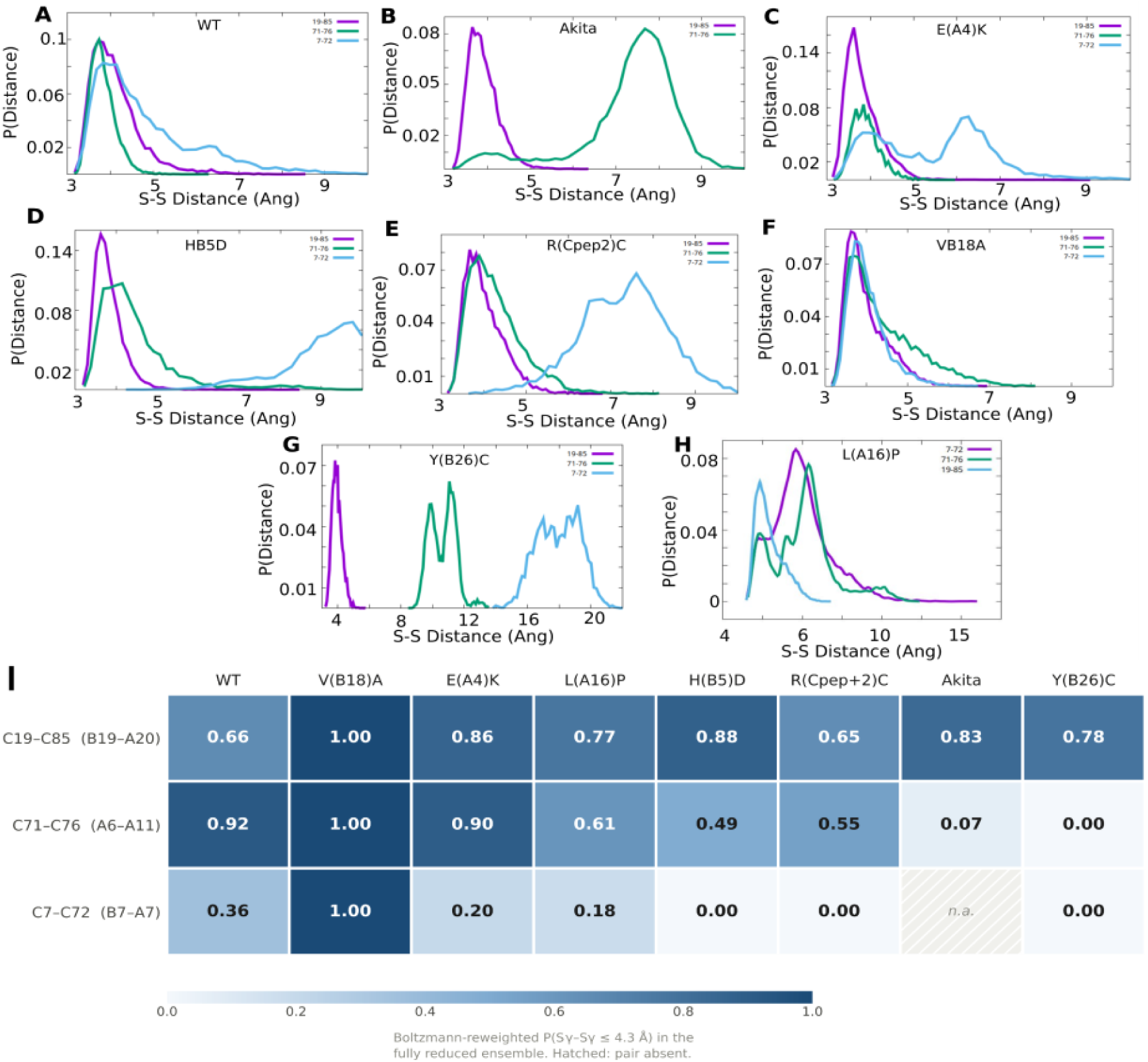
Sγ–Sγ distance distributions for the three native pairs in the DelCys ensemble. P(Sγ–Sγ distance) for Cys19–Cys85 (B19–A20), Cys71–Cys76 (A6–A11) and Cys7–Cys72 (B7–A7). (**A**) WT, (**B**) *Akita*, (**C**) E(A4)K, (**D**) H(B5)D, (**E**) R(Cpep+2)C, (**F**) V(B18)A, (**G**) Y(B26)C, (**H**) L(A16)P. Note that x-axis ranges differ between panels, and that panel H uses a different color assignment (see panel legends). The B7–A7 trace is absent for *Akita*, in which C(A7)Y removes Cys72. **I)** Probabilities of the three disulfide pairs coming within compatible distances in the delCys conformational ensemble for the different proinsulin variants.

If MIDY mutations prolong the interval during which cysteines remain unpaired, the effect should appear as reduced Sγ–Sγ proximity in their delCys forms.

In WT, the S-S distance for all three pairs peaks between 3.7 and 4.0 Å. For the delCys WT, P(S–S) is 0.92 for A6–A11 (71-76), 0.66 for B19–A20 (19-85), and 0.36 for B7–A7 (7-72), the last with the longest tail. Overall, all the S-S distributions in delCys WT peak at short distances that is disulfide-competent, with the B7-A7 bond showing the highest barrier. These distributions, consistent with the free-energy profiles, suggest that the more compact conformations favored by WT are also compatible with forming the correct disulfide bonds required for pro-insulin function. Interestingly, the mutants deviate from the WT in distinct, mutation-specific ways, consistent with their diverse free-energy profiles. *Akita* retains a sharp B19–A20 peak at 3.7 Å (P = 0.83). However, the A6–A11 distribution for *Akita* displays bimodality, with a dominant population incompatible with forming the A6-A11 disulfide (P = 0.07). Since the Cys7 mutation in *Akita* already results in loss of the B7-A7 disulfide, these distributions suggest that *Akita*’s conformational landscape leaves only one disulfide pair, B19-A20, disulfide-competent. This leaves three cysteines in *Akita*, B7 (Cys7), A6, and A11, disulfide-incompetent. H(B5)D similarly shows a severely disrupted S-S distribution, with B7-A7 distances incompatible with disulfide formation (P = 0.00). While the A6-A11 distribution peaks at disulfide-compatible distances, the fraction of the population that is disulfide-compatible for this bond drops in comparison to the WT (P = 0.49). The B19-A20 disulfide pair distances largely remain unaffected (P = 0.88) (Figure S3). These distance distributions suggest that, in conformations accessed by delCys H(B5)D, 4 of the 6 disulfide bonds remain vulnerable to mispairing or remain unpaired. Similarly, the delCys Y(B26)C conformational ensemble shows complete disruption of disulfide compatibility for the A6-A11 and B7-A7 cysteine pairs (P = 0.00 for both), with the entire distribution falling in the incompatible region. As with H(B5)D and *Akita*, the B19–A20 pair remains largely unaffected (P = 0.78) and is the only cysteine pair capable of forming disulfide bonds. In R(Cpep+2)C, two cysteine pairs, B19-A20 and A6-A11, show WT-like disulfide-competent distributions (P = 0.65 and 0.55). The B7-A7 distances, by contrast, are completely incompatible in the delCys R(Cpep+2)C conformational ensemble (P = 0.00). In E(A4)K, the B19-A20 and A6-A11 distance distributions show WT-like competence (P = 0.86 and 0.90). Interestingly, the B7-A7 distribution, unlike the WT, shows a bimodal signature, with almost equal populations in disulfide-competent and incompetent states (P = 0.20). V(B18)A is the only variant in which the distance distribution of all three pairs remains narrow and near-native, and it carries the highest B7–A7 probability of any system (1.00). L(A16)P lies at the opposite end of the spectrum, with all three cysteine pairs showing broad distributions significantly displaced from the WT and long tails (P = 0.77, 0.61 and 0.18).

Overall, the distributions suggest that the B19-A20 cysteine pair is the least affected by changes in the conformational ensemble caused by MIDY mutations. In contrast, the B7-A7 pair is most strongly affected by MIDY mutations, showing completely incompatible behavior in all variants except WT and V(B18)A, and only partial compatibility in E(A4)K. The disruption to A6-A11, however, is less prominent than B7-A7 but more affected than B19-A20. This cysteine pair is completely incompetent in *Akita*, Y(B26)C, L(A16)P, while being largely unaffected in the other variants. Summing over the three pairs gives a single index of native disulfide competence — ΣP(S–S). Crucially, this metric spans a ~4-fold range: V(B18)A 3.00, E(A4)K 1.96, WT 1.94, L(A16)P 1.56, H(B5)D 1.37, R(Cpep+2)C 1.20, *Akita* 0.90 (two pairs only), Y(B26)C 0.78. This range greatly exceeds the variation in well depth across the same systems. A variant can therefore be only mildly destabilized thermodynamically and still be close to incapable of presenting its cysteines in a pairing-competent geometry.

### Keep mutants show that each disulfide bond can constrain the ability to form subsequent bonds in a sequence dependent manner

To isolate each disulfide bond’s contribution to proinsulin conformational stability, we performed Keep simulations for WT, E(A4)K, H(B5)D, and L(A16)P (Figure 6). In each keep variant, we retain one disulfide bond while leaving the other two cysteine pairs reduced. Interestingly, the introduction of any of the three disulfides restores the global minimum to a compact configuration in WT and all three MIDY mutants under study, with small difference in H-bonds (Figure S4). However, the ability of proinsulin to sample intermediate, partially folded configurations vastly differs in a sequence-dependent manner, and among different Keep conditions.

**Figure 6:**
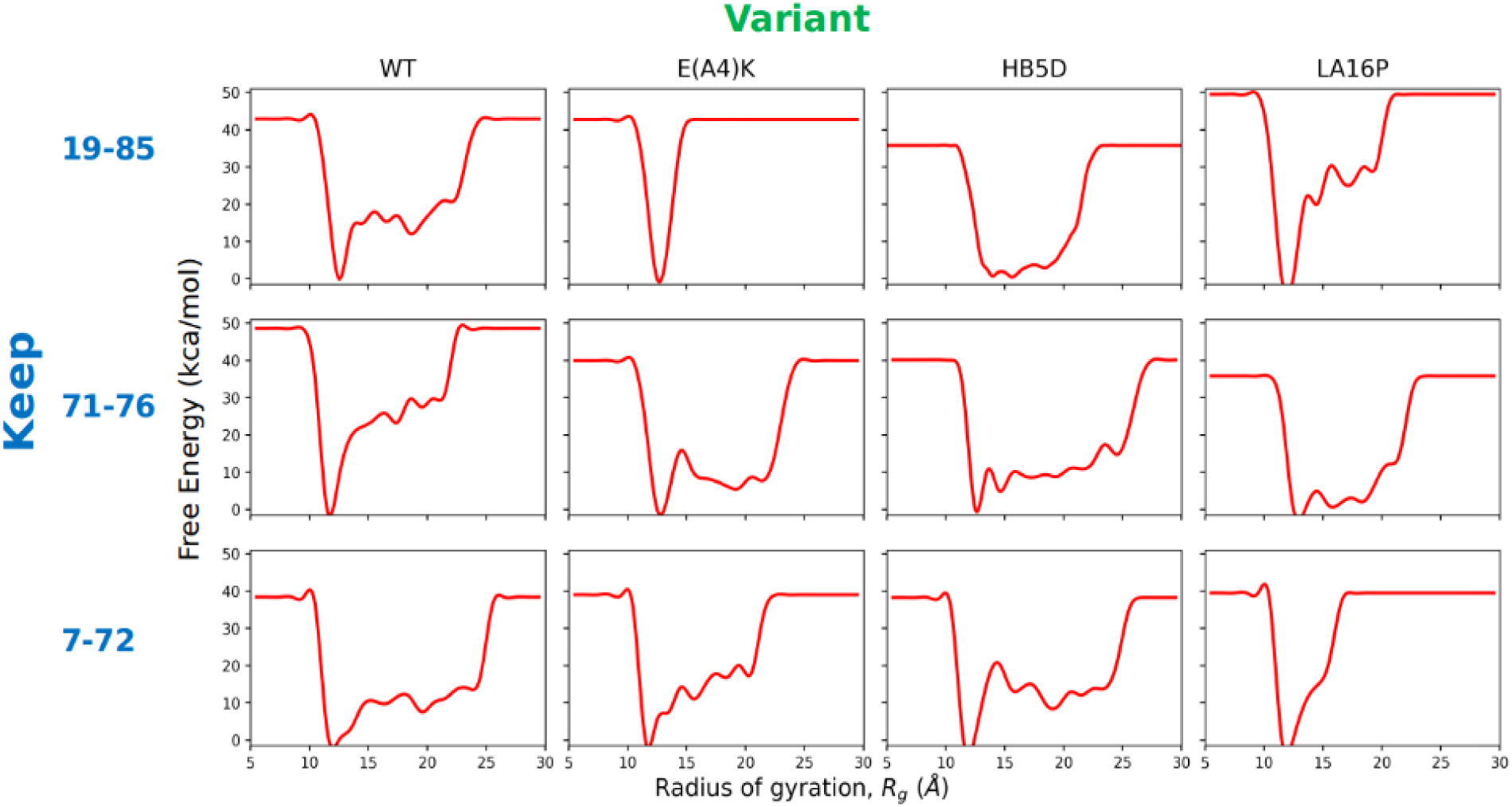
Single-bond (Keep) free-energy profiles. Profiles for WT, E(A4)K, H(B5)D and L(A16)P in the three Keep conditions: Keep19–85 (B19–A20, top row), Keep71–76 (A6–A11, middle row) and Keep7–72 (B7–A7, bottom row). All profiles are zero-referenced to their global minimum.

In WT, all three Keep conditions leave shallow local minima between ~13 and 22 Å at different heights above the global minimum. Interestingly, introducing any of the 3 disulfides decreases the likelihood of partially open or fully open states compared with the delCys WT free energy profile (Figure 1A). Among the three disulfides, the A6-A11 pair alone almost entirely restores the free energy profile to the compact region, followed by B19-A20 and B7-A7. This ordering, however, varies by variant.

E(A4)K is rescued most completely by Keep19–85 (B19-A20), with a compact global minimum and a large barrier to accessing open conformations. In contrast, with only the A6-A11 (Keep71-76) bond in place, E(A4)K shows a secondary local minimum at 17–21 Å, with a barrier of 8 kcal mol−1. A similar effect was observed with the B7-A7 (Keep7-72) bond intact. H(B5)D, the sequence variant which is almost entirely destabilized in its delCys form (Figure 1, H(B5)D), gets rescued significantly by the B7-A7 bond (Keep7-72). The Keep71-76 and Keep19-85 versions show very little impact in rescuing H(B5)D behavior compared to the delCys condition. Similarly, the L(A16)P free energy profile is best rescued under the Keep7-72 conditions (B7-A7 bond), followed by the B19-A20 (Keep19-85). The A6-A11 bond (Keep71-76) alone has no stabilizing effect on L(A16)P.

None of the twelve conditions reproduces the corresponding with-SS profile (Figure 1) exactly. The Keep variant PMFs suggest that while individual disulfide bonds can constrain the accessible conformational space, they are not sufficient to fully rescue proinsulin stability. This phenomenon is further influenced by sequence changes in MIDY variants.

We further ask: once one native disulfide is in place, how does it influence the ability of the remaining two cysteine pairs to approach one another? In Figures 7A-D and S5 and S6, we express how the probability of two unbonded cysteine pairs is influenced by holding the third pair in place, and compare it to the corresponding probabilities in the delCys form. In other words, how does one bond influence the propensity of the other two bonds to form?

**Figure 7:**
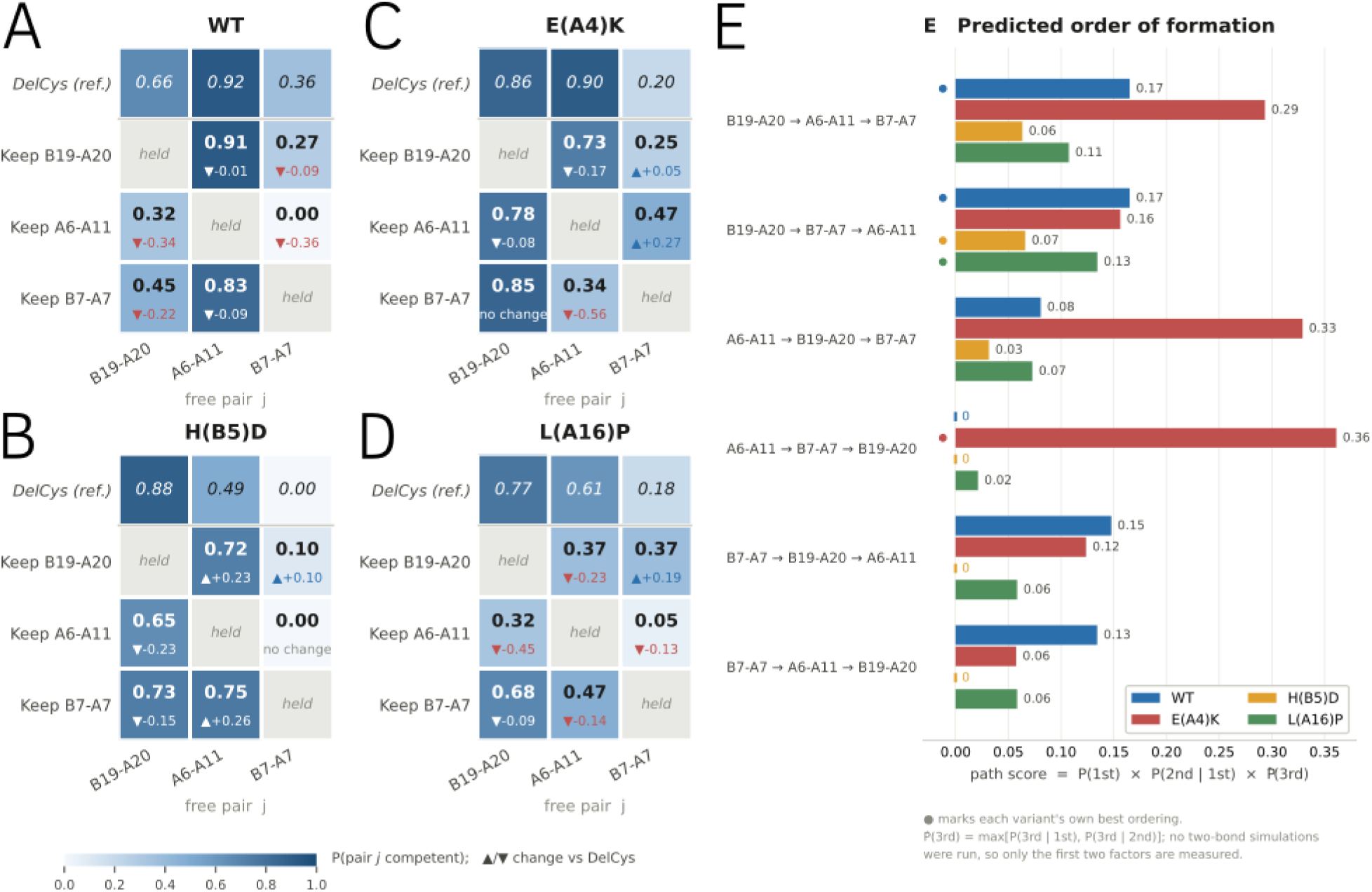
Influence of each retained disulfide on the competence of the two free pairs. (A–D) Conditional pairing competence for (A) WT, (B) E(A4)K, (C) H(B5)D and (D) L(A16)P. Each cell gives P(j | i), the Boltzmann-reweighted probability that free pair j is within the Sγ–Sγ cutoff, evaluated in the ensemble in which bond i is retained. The top row of each panel is the fully reduced delCys reference, P(j | ø); the three rows below it are the Keep conditions. The retained pair in each Keep condition is constrained by construction and is marked held. Colour encodes magnitude on a single sequential scale shared by all panels; the annotation beneath each Keep value gives the change relative to the reduced reference of the same panel, with ▴ indicating an increase and ▾ a decrease. Cells marked no data correspond to a Keep simulation that was not available. (E) Predicted order of formation. Each of the six orders in which the three native bonds could form is scored as P(1st | ø) × P(2nd | 1st) × P̂(3rd), where the first two factors are taken directly from the panels above and P̂(3rd) = max[P(3rd | 1st), P(3rd | 2nd)] is an upper-bound estimate, no two-bond simulations having been performed. Filled circles mark each protein’s highest-scoring order; a tick at zero denotes an order that was evaluated and scored zero, as distinct from one that could not be evaluated. Path scores rank geometric permissiveness and are not absolute probabilities of formation.

In the delCys reference row, the same ordering appears in all four proteins. B19–A20 and A6–A11 are readily competent, with probabilities ranging between 0.61 and 0.92. In contrast, B7–A7 is the least accessible pair everywhere, at 0.36 in WT and lower in every variant: 0.20 in E(A4)K, 0.18 in L(A16)P. In H(B5)D, this pair is never observed within the disulfide-competent distance cutoff. The inter-chain bond that bridges the B-chain N-terminal region to the A-chain is therefore the geometrically hardest of the three to form from the reduced state, and it is the first to be lost.

Interestingly, retaining a bond more often restricts the remaining pairs than assists them. Twelve of the sixteen measurable cells fall below their reduced-state reference (Figure 7A-D). In WT, keeping A6–A11 in place halves the competence of B19–A20 and abolishes B7–A7 entirely. Therefore, in WT, holding the intra-A-chain bond in place first leaves the chain least able to complete the remaining two. In contrast, holding either inter-chain bond in WT is more productive. Forming B19–A20 first leaves the probability of A6–A11 essentially untouched, and B7–A7 leaves it at 0.83. However, in E(A4)K, holding A6–A11 leaves B19–A20 at 0.78 and raises B7–A7 from 0.20 to 0.47, a net positive effect in the ability to form the correct set of disulfide bonds. H(B5)D shows a comparable rescue of A6–A11 when B7–A7 is held in place. In L(A16)P holding B19–A20 doubles the probability of B7–A7 while reducing A6–A11.

A single retained bond can therefore either open or close the route to the remaining pairs depending on the mutation. However, the direction of this effect cannot be predicted from the delCys geometry alone. Some effects are mutant-specific and structural and cannot be rescued by partial bond formation. For example, B7–A7 in H(B5)D bonding probability remains zero in every condition in which it can be measured, suggesting that forming other bonds does not increase the likelihood of this bond forming. Based on the probabilities of disulfide-competent states (for all pairs) in the delCys condition and the 3 different Keep conditions, we compute the most likely order of bond formation in Figure 7E.

In WT, the two highest-scoring orders both begin with B19–A20 (0.17 each), and no order beginning with B7–A7 exceeds 0.15. The prediction that the B19–A20 inter-chain bond forms first is consistent with the established folding order of proinsulin, in which this pair is the first to appear and the last to be lost^8^. The most likely order for L(A16)P also has the same first bond as WT (B19–A20) but at roughly three-quarters of the WT score (0.13). However, our simulations show that every route is weak, with no single dominant route. Similarly, our simulations show that the only feasible route for H(B5)D to form all bonds is to form B19–A20 first. In sharp contrast, E(A4)K favours an order beginning with A6–A11 (0.36) and reaches the highest score of the four proteins.

These results rank the order of disulfide formation permitted by different chain geometries, independent of the rate at which the oxidoreductase machinery traverses them. Overall, the conditional map suggests that the three native disulfides are not independent: each bond changes the geometry available to the others. Further, these effects are mutation-specific, and the same constraint that is most restrictive in the wild-type chain is the most permissive in E(A4)K.

## Discussion

Proinsulin has an unusual folding problem: the covalent constraints that stabilize its native structure are themselves products of the folding process. The chain must reach conformations in which particular cysteine pairs are simultaneously proximal and accessible, and it must do so inside an oxidizing compartment where any unpaired thiol remains chemically reactive. The conformational ensemble that precedes disulfide formation is therefore not merely a prelude to folding but part of its mechanism. Before native disulfide bonds are installed, proinsulin lacks the covalent constraints that stabilize the mature fold and, in this respect, is approximated by the cysteine-free delCys construct reported previously^11^.

The rapid transition of nascent proinsulin to a disulfide-bonded state in the ER folding environment makes it extremely challenging to study the nascent proinsulin chain experimentally. Molecular simulations provide a complementary means to examine such otherwise transient conformational states at atomistic resolution. The simulations reported here characterize the disulfide-free ensemble of wild-type proinsulin and seven MIDY variants, allowing us to determine how disease-associated substitutions alter the conformational landscape before the native disulfide constraints are held in place.

Our simulations show that the conformational landscape accessible to the proinsulin chain determines which pairs can react. Further, each disulfide bond that forms reshapes the landscape available to the next. Within that picture, the MIDY substitutions do not share a single mechanism of destabilization. They shift the reduced-state ensemble in different ways, and the pairs that can no longer react differ accordingly. Our single-molecule simulation results connect to what is already established about the proinsulin folding pathway.

Our contact maps with delCys proinsulin (and delCys MIDY) help us see how sequence changes can alter the conformational space even before a single disulfide bond is in place. In the reduced wild-type chain, the contacts that persist are overwhelmingly between the B-chain and the A-chain, and the MIDY substitutions remodel this core (Figures 3, 4). Resolved to individual residue pairs (Figure S1), the loss is concentrated on the B-chain N-terminal segment. His5 loses its A-chain partners in five of the seven variants, with Asn3–Ser77, Gln4–Cys76 and Leu11–Val68 each lost in three or four. The B-chain-A-chain interactions also host two disulfide bonds B7-A7 and B19-A20, making any disruptions to this interface detrimental to the ability to form the correct disulfide bridges. Our results further strengthen the hypothesis that insulin has evolved at the edge of foldability, its sequence optimized for receptor binding at some cost to folding efficiency^17^. The B-chain acts as a stereospecific switch in which foldability and function are inversely regulated^18^. A marginally stable B-chain–A-chain interface in the reduced chain reflects this marginal stability.

The most direct connection to the disulfide literature concerns the A6–A11 bond (Cys71–Cys76 in the present numbering). Chang et al. found des-A6/A11 insulin the least disrupted of the three des-mutants^7^, while Haataja et al. showed that a lose-A6/A11 proinsulin forms the two inter-chain bonds, traffics through the secretory pathway and is secreted with an efficiency comparable to wild-type^8,14^.

Our simulations approach the same bond from the opposite direction. The lose-A6/A11 construct lacks this bond and asks whether the rest of the chain can fold without it, whereas our Keep71–76 (A6-A11) condition retains only this bond and asks what it does for the pairs that have yet to form. We did not run the two-bond simulation that would be its direct counterpart, so the two are complementary rather than equivalent. What Keep71–76 shows is that retaining A6–A11 still compacts the chain (Figure 6) but leaves the remaining pairs least able to react. In WT, it halves the competence of B19–A20 and abolishes B7–A7 altogether (Figure 7A), and the formation orders that begin with A6–A11 are the lowest-scoring of the six (Figure 7E). A bond closing a five-residue intra-helical loop therefore constrains the chain locally without positioning the pairs that must react next. The two observations converge from either side: removing A6–A11 costs the chain little, and holding it does not facilitate the other two bonds to form. Independent structural work points the same way: in mature insulin the A6–A11 bond modulates conformational transitions allosterically rather than fixing chain topology, and analogues in which it is replaced by a non-reducible linker remain active while their dynamics change^19^. Its role appears to be local and regulatory in the folded protein and, on this evidence, local in the folding chain as well.

Our delCys and Keep simulations also help us predict the sequence of disulfide bond formation, based on the probabilities of different cysteine pairs being in disulfide-competent distances in various conformational ensembles (Figure 7E). For WT, the two highest-scoring orders both begin with B19–A20, consistent with oxidative refolding studies where this pair is the first to appear and the last to be lost^3,5,8^. This overlap is interesting because the bond-formation sequence in our simulations is scored based on the probabilities of the three cysteine pairs coming within an interaction radius at equilibrium, under the delCys and Keep conditions. It therefore ranks the orders a given chain geometry permits, independent of the rate at which the oxidoreductase machinery traverses them. Agreement with the experimentally established bond-formation order therefore suggests that the protein-sequence-dictated conformational ensembles influence the order in which disulfides form to achieve the functional disulfide configuration.

Additionally, disulfide formation probabilities under different conditions reveal the opportunity for mispairing due to increased cysteine availability from unsatisfied disulfide bonds. Broadly, our simulations reveal that the destabilization of the delCys ensemble due to mutations makes it less competent to form the correct repertoire of disulfides. Experimental evidence suggests that insulin disulfide isomers with non-native connectivity are not merely transient. Such non-native disulfides have been identified to represent genuine kinetic traps^20^. A “nonfoldable” insulin analogue retains native activity once folded, yet folds with severely impaired efficiency, showing that folding competence and native-state stability are separable properties of the same sequence^21^. We observe a similar separation between ΣP(S–S) and free-energy well depth in the disulfide-bonded state (Figure 1). Our per-pair values identify, for each variant, which cysteine pairs are most likely to remain unbonded, viz. A6–A11 in *Akita*, B7–A7 in H(B5)D and R(Cpep+2)C, and both A6–A11 and B7–A7 in Y(B26)C.

Haataja et al. examined seven MIDY proinsulins in Min6 and INS832/13 β-cells, six of which overlap with our set^14^. Their measurements provide three per-variant observables against which we can test our delCys simulations. These include the oxidized fraction of newly-synthesized proinsulin, secretion efficiency, and whether folding and secretion are rescued in the lose-A6/A11 background. Table S1 and Figure 8, at the end of this section, set these alongside our results. Figure S7 further shows a schematic summary of our findings.

**Figure 8:**
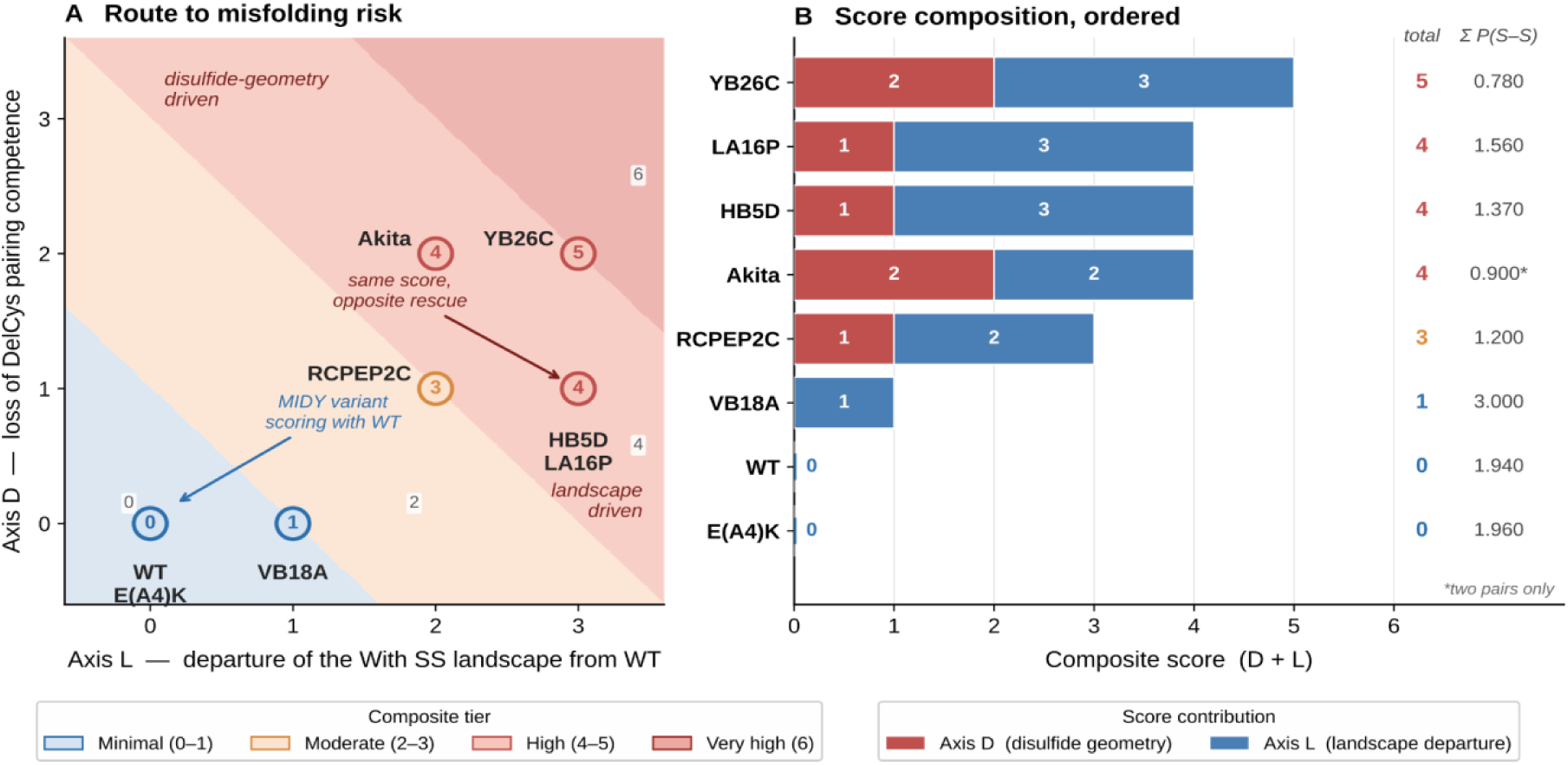
Two-axis summary of stability and misfolding risk across the variants. (**A**) Route map. The two axes are scored in different disulfide conditions and share no input. Axis D scores loss of pairing competence in the delCys ensemble from ΣP(S–S) relative to WT (0, ≥ WT; 1, 0.6–1.0× WT; 2, 0.25–0.6× WT; 3, < 0.25× WT). Axis L scores departure of the *With SS* profile from that of WT, which rises monotonically from a single minimum at *R*_g_ ≈ 12 Å by ~31 kcal mol^−1^ at 20 Å (0, single minimum and a rise ≥ 25 kcal mol^−1^ by 20 Å; 1, single minimum, rise 15–25 kcal mol^−1^; 2, a secondary minimum within ~5 kcal mol^−1^ of the global one, or rise 8–15 kcal mol^−1^; 3, two or more minima within ~3 kcal mol^−1^ of one another spanning the compact and expanded regions, or total rise < 8 kcal mol^−1^, that is, no thermodynamic preference for the compact state). The highest clause that applies is taken. Background shading gives the composite tier; white diagonals are lines of constant composite score D + L. (**B**) Composite score decomposed into its two contributions and ordered, with measured ΣP(S–S) annotated. *Akita* is scored on the two native pairs it retains, C(A7)Y having removed the B7–A7 partner, and its ΣP(S–S) is compared with the corresponding two WT pairs (1.58). Two features are deliberately visible rather than smoothed over: H(B5)D and L(A16)P fall on the same point although they differ experimentally in rescuability, and E(A4)K scores with WT on both axes, the clearest case in which our reduced-state and oxidized-state descriptors both miss a variant that is impaired in cells.

Our simulations recapitulate the mildest experimental phenotype. In our simulations, V(B18)A is the only variant in our set that presents all three native pairs at essentially full competence, with the highest ΣP(S–S) of any system, wild-type included. Consistent with our results, this variant displays demonstrable anterograde trafficking with ~32% secretion, significantly above every other mutant, with detectable conversion to mature human insulin. Haataja et al. attribute its mildness to a packing defect that enlarges the range of positions accessible to Cys(B19) and its Cys(A20) partner without precluding their pairing. The S-S distance distributions show exactly that pattern, narrow and near-native rather than entirely displaced (Figure 5F).

At the severe end of the spectrum, Y(B26)C has the lowest ΣP(S–S) of the series (0.78). In this variant, both A6–A11 and B7–A7 are entirely incompetent in its delCys ensemble, leaving B19–A20 as the only competent pair. Interestingly, Y(B26)C is the only variant reported to be experimentally resistant to rescue in the lose-A6/A11 background^14^. In our simulations, Y(B26)C) contact maps show the largest loss of wild-type B-chain–A-chain contacts among all variants (Figure 4A).

*Akita* is comparable, but via a different route. C(A7)Y removes Cys72 outright, and our simulations add the non-obvious consequence that A6–A11, remote in sequence from the mutation, also loses its geometry (P = 0.07). *Akita* proinsulin therefore presents only B19–A20 competently and carries three thiols, Cys7, Cys71 and Cys76, without native partners. This could provide a potential molecular basis for *Akita*’s experimentally observed co-precipitation with wild-type proinsulin under non-reducing conditions along with blockade of wild-type ER export^11,22^.

Agreement is less direct for variants whose pathogenic effects arise through mechanisms beyond disruption of the three native disulfide pairs. Two discordances account for most of it. R(Cpep+2)C has the highest oxidized fraction of the series, statistically indistinguishable from wild-type. Yet is severely secretion-defective; its defect is the extra, seventh cysteine introduced at the C–A junction, which has no native partner and is exposed on the proinsulin surface. Our analysis scores only the three native pairs and is therefore constitutionally blind to this mechanism. Conversely, E(A4)K is indistinguishable from wild-type on every measure we compute — ΣP(S–S) of 1.96 against 1.94, the fewest lost B-chain–A-chain contacts of any variant (5, Figure 4A). Yet it belongs experimentally to the impaired, rescuable subgroup. Haataja et al. attribute its behavior to loss of an E(A4)–R(Cpep+2) salt bridge that stabilizes the proximal A-chain helix, an interaction whose consequences may emerge only in the oxidized or partially oxidized chain rather than in the fully reduced ensembles we sample. H(B5)D is an intermediate case. Haataja et al. place it in the rescuable subgroup and propose that the B5 imidazole alters the positions and solvation of A6-A11 cysteines. In our delCys ensemble H(B5)D retains B19–A20 (0.88) but halves A6–A11 relative to wild-type (0.49 against 0.92) and loses B7–A7 entirely. While our single molecular readout for A6-A11 bond weakening probability agrees with experiments, it does not predict a near-complete loss of A6–A11 that the experiments suggest.

Our results bear on how the MIDY series should be partitioned with respect to the proteostatic fates of mutant proinsulin in the beta-cell ER. The two subgroups of Haataja et al. are defined operationally by whether folding and export are restored in the lose-A6/A11 background, and are rationalized with two separate structural arguments. The first is perturbation of the A6–A11 environment, and the second is obstruction of B19–A20 disulfide formation^14^. Our simulations agree at the extremes but indicate that two mechanisms need not be invoked. In every variant, the mutation acts through one quantity, the free-energy landscape of the reduced chain. This landscape determines which native Cys pairs are presented at disulfide-competent separation and, consequently, whether the chain is more likely to enter a productive oxidative-folding trajectory or a proteostasis-compromising state prone to non-native disulfide capture and ER retention. Subsequently, the phenotype follows from which pairs that ensemble still holds at disulfide-competent separation. V(B18)A, E(A4)K and wild-type retain all three while L(A16)P retains all three at reduced competence. R(Cpep+2)C and H(B5)D lose B7–A7. *Akita* loses A6–A11 by conformational incompetence and, by mutation, B7–A7. Y(B26)C loses both A6-A11 and B7-A7. The Keep simulations further emphasize the importance of forming the ‘correct’ disulfide first. Since an inter-chain bond holds the remaining pairs nearer to the disulfide-competent distance than A6–A11 does (Figure 7A–D), an early failure propagates by limiting subsequent native pair formation and increasing the likelihood that the mutant remains subject to ER quality control rather than productive export.

The published rescue data fit a continuum rather than a dichotomy. Secretion spans substantial rescue in H(B5)D, R(Cpep+2)C and E(A4)K, while a sub-significant trend in V(B18)A, a large-variance partial effect in Y(B26)C, and none in L(A16)P^14^. MIDY mutants likewise differ continuously in how strongly they block co-expressed wild-type proinsulin^23,24^ and in how readily the cell disposes of them^25^. Figure 8 maps the simulation predictions onto two axes measured under different disulfide conditions, so neither is derived from the other. The order is WT = E(A4)K < V(B18)A < R(Cpep+2)C < *Akita* = H(B5)D = L(A16)P < Y(B26)C.

Our results should also be interpreted within the bounds of the limitations of our study. The disulfide sequence scores in Figure 7E rest on two measured factors and one estimated third. No two-bond simulations have been run; they rank geometric permissiveness rather than true probabilities of a sequence. Most importantly, a single chain in water, like our simulations here, cannot represent a key process that dominates the phenotype in cells; intermolecular disulfide-linked complex formation, the proximate cause of ER retention and dominant-negative blockade^11,13,14,26^. Likewise, the ER folding machinery that determines whether a misfolded species is retained, degraded or released^25,27,28^ is absent in these simulations. The discordances in Table S1 fall precisely where these factors would matter. Finally, the delCys ensemble is the right reference for which pairs a sequence can present, but it is an equilibrium ensemble of the complete chain, not a model of co-translational oxidation.

Taken together, these simulations show that the three native disulfide bonds collectively enforce a narrow compact minimum. Although any single disulfide bond restores compaction, only the inter-chain bonds preserve compatible geometries among the remaining cysteine pairs. DelCys native-pair geometry and the B-chain–A-chain contact core discriminate MIDY variants more sharply than free-energy well depth. Both quantities are computable from sequence alone, offering a route to triage newly identified *INS* variants. More broadly, the DelCys and Keep frameworks may be applicable to disulfide-rich proteins whose disease variants impair oxidative folding, identifying conformational states that favor productive proteostasis versus non-native disulfide capture, ER retention, and proteotoxic burden.

## Methods

### System preparation

Initial structures for WT proinsulin and the seven MIDY variants (*Akita* [C(A7)Y], E(A4)K, H(B5)D, R(Cpep+2)C, V(B18)A, Y(B26)C and L(A16)P) were generated independently with AlphaFold3^29^. Proinsulin numbering is used throughout: B-chain, residues 1–30; C-peptide region, 31–65; A-chain, 66–86. Residues 31–65 comprise the 31-residue C-peptide together with its flanking dibasic cleavage sites (Arg31–Arg32 and Lys64–Arg65), and are referred to below as the C-peptide region. The three native pairs are therefore Cys7–Cys72 (B7–A7), Cys19–Cys85 (B19–A20) and Cys71–Cys76 (A6–A11). For delCys simulations all six cysteines were modeled as free thiols. For Keep simulations one bond was retained and the other two reduced, giving three conditions per protein (Keep19–85, Keep71–76, Keep7–72). Each system was solvated in explicit TIP3P water with neutralizing counterions; topology and coordinate files were prepared in VMD^30^ using the CHARMM36 force field^31^.

### Metadynamics

Well-tempered metadynamics was performed in NAMD^32^ with the collective-variables module^33^. Periodic boundary conditions were applied with particle-mesh Ewald electrostatics (grid spacing 1.0 Å); van der Waals and short-range electrostatic interactions used a 12 Å cutoff with a 10 Å switching distance and a 13.5 Å pair-list distance. Bonds to hydrogen were constrained, and a 1 fs timestep was used. Temperature was held at 310 K by Langevin dynamics (damping 3 ps^−1^, hydrogens excluded) and pressure at 1.01325 bar by a Langevin piston (period 100 fs, decay 50 fs) with a flexible isotropic cell. The collective variable was the Cα radius of gyration of the full chain. Production runs of at least 200 ns per system were performed, with coordinates, velocities and extended-system data carried between consecutive runs through binary restart files. Finally, the free-energy profiles were reconstructed from the accumulated bias and smoothed with a Gaussian kernel of width 0.3 Å for presentation; minima and intervening barriers were located algorithmically on the smoothed profile.

### Ensemble definition and reweighting

All structural analyses were performed on the free-energy-minimum ensemble of each system. The converged PMF was parsed, its minima located on the *R*_g_ coordinate, and only frames whose Cα radius of gyration lay within ±1.0 Å of a minimum were retained; contact maps use the global minimum of each system, and the wild-type reference is its compact minimum.

Because well-tempered metadynamics samples a biased distribution, a raw frame count is a property of the biased ensemble rather than a physical probability. All probabilities reported here are therefore reweighted onto the equilibrium distribution of the collective variable. Frames were binned on *R*_g_ using the bin centres of the converged PMF, and a probability was evaluated as

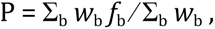

where *f*_b_ is the fraction of frames in bin *b* satisfying the criterion and *w*_b_ = exp[−*F*(*b*) ⁄ *k*_B_*T*] is the equilibrium weight of that bin from the PMF *F*, with *T* = 310 K. Bins the trajectory never visited receive no weight and drop out of both sums. Trajectories were read at a stride of 10 frames.

### Native-pair geometry

Sγ–Sγ distances were measured for the three native pairs, and the native-pair contact probability P(S–S) was defined as the reweighted probability that Sγ–Sγ ≤ 4.3 Å, a criterion consistent with the S–S proximity cutoff used in simulation studies of thiol–disulfide exchange^34^. ΣP(S–S) denotes the sum over the three native pairs, or over the two surviving pairs in *Akita*, in which C(A7)Y removes Cys72.

### Conditional pairing competence and formation-path scoring

The Keep and DelCys ensembles were combined into a conditional measure of how the presence of one native disulfide alters the accessibility of the other two. For each protein, P(*j* | *i*), the reweighted probability that free pair *j* lies within the Sγ–Sγ cutoff in the ensemble in which bond *i* is retained, was evaluated for the two free pairs in each of the three Keep conditions, and compared against the fully reduced reference P(*j* | ∅) from the delCys ensemble. The retained pair in each Keep condition is constrained by construction and is not scored. Each Keep cell is annotated with the change relative to the reduced reference of the same protein, Δ(*j* | *i*) = P(*j* | *i*) − P(*j* | ∅).

The grid was then used to rank the six orders in which the three native bonds could form. For an ordering π = (π_1_, π_2_, π_3_) the path score is

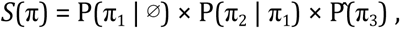

in which the first two factors are measured directly — the first bond forms from the fully reduced state, the second from the ensemble in which the first is already present — while the third has no direct measurement, no two-bond simulations having been performed, and is estimated as P̂(π_3_) = max[P(π_3_ | π_1_), P(π_3_ | π_2_)], the more favourable of the two available single-bond conditions. This is an upper bound under the assumption that the two constraints do not act cooperatively on the remaining pair. Path scores are reported as a ranking of the orders a given chain geometry permits and are not absolute probabilities of formation.

### Contact maps

Inter-residue contact maps were computed over the minimum ensemble defined above. A residue pair was counted as in contact in a frame when the closest distance between any pair of their heavy atoms was ≤ 4.5 Å, and the contact frequency is the reweighted probability of that condition. Pairs separated by fewer than three residues in sequence were excluded throughout. For the comparative analysis, pairs were classified by the chains they connect, B-chain–C-peptide, B-chain–A-chain or C-peptide–A-chain — and intra-chain pairs were excluded. A contact was counted as present when its frequency reached 0.30; against that definition, every inter-chain pair present in at least one of the two ensembles being compared falls into exactly one of four classes: present in the reference and absent in the variant, absent in the reference and present in the variant, or present in both with lower or with higher frequency. Individual pairs were ranked separately for those that switch completely between the occupied and unoccupied states and those that weaken or strengthen without switching.

## Acknowledgements

The authors acknowledge the Raven High-Performance Computing System (Max Planck Institute) and the ANVIL HPC cluster at Purdue University (through the ACCESS project BIO240302) from the U.S. National Science Foundation Advanced Cyberinfrastructure Coordination Ecosystem: Services & Support (ACCESS) program.

## Data availability

All original data reported in this study were generated and analyzed by the authors. The corresponding author can provide the free-energy profiles, contact maps, disulfide-distance distributions, and analysis scripts generated in this study upon request.

## Additional information

Supplementary Information accompanies this paper at https://www.nature.com/srep/

## Author contributions

S.R. and A.A. designed experiments. S.R. generated research data. S.R. and A.A. interpreted the results. S.R., L.W, K.P., and A.A. wrote the manuscript. L.W. and K.P assisted in preparation of schematics. All authors edited the manuscript and contributed to the discussion.

