## Supplemental File for "Disulfide Bonds Govern the Conformational Landscape of Proinsulin: Metadynamics of Wild-Type and MIDY Variants"

*Corresponding authors: Anoop Arunagiri (arunagiri@etsu.edu) or Srivastav Ranganathan (sranga88@pks.mpg.de)


### Supplementary Figures

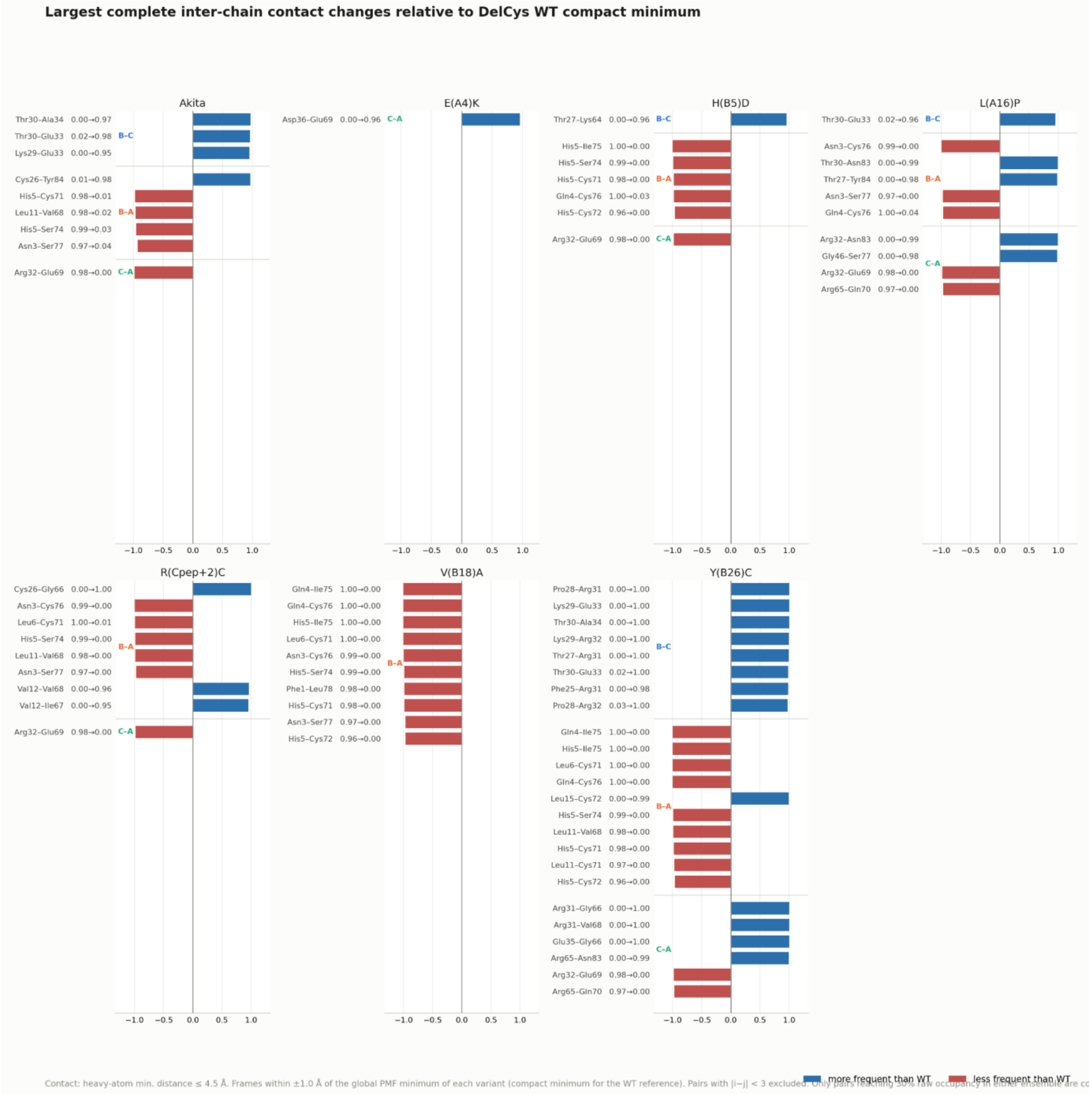



**Figure S1:** Inter-chain contacts completely lost or completely gained in each MIDY variant relative to delCys WT. Residue pairs whose contact occupancy switches completely between the occupied and unoccupied states, defined as $\leq 0.05$ in one ensemble and $\geq 0.95$ in the other; these are the pairs excluded from the ranking in Fig.

S2, whose number is given beneath each panel there. Panels are (A) Akita, (B) E(A4)K, (C) H(B5)D, (D) L(A16)P, (E) R(Cpep+2)C, (F) V(B18)A and (G) Y(B26)C, each compared against the delCys WT compact-minimum ensemble. Within a panel, pairs are grouped by the interface they span — B-chain–C-peptide, B-chain–A-chain and C-peptide–A-chain, labelled at the left of each group — and ordered by the occupancy they held in the ensemble in which they were present. Red denotes a contact present in WT and absent in the variant, blue a contact absent in WT and present in the variant; the annotation beside each label gives the WT occupancy followed by the variant occupancy. Losses and gains are drawn from separately, so that a variant with many more of one kind cannot exclude the other from the panel. Bar length is ±1 by construction for every pair shown; the informative content is the identity of the pairs and the interface they belong to. All panels share a common row spacing, so panel B carries a single bar because E(A4)K has only one completely switched contact. Intra-chain pairs, and pairs separated by fewer than three residues in sequence, are excluded throughout; only pairs reaching 30% raw occupancy in at least one of the two ensembles are compared.

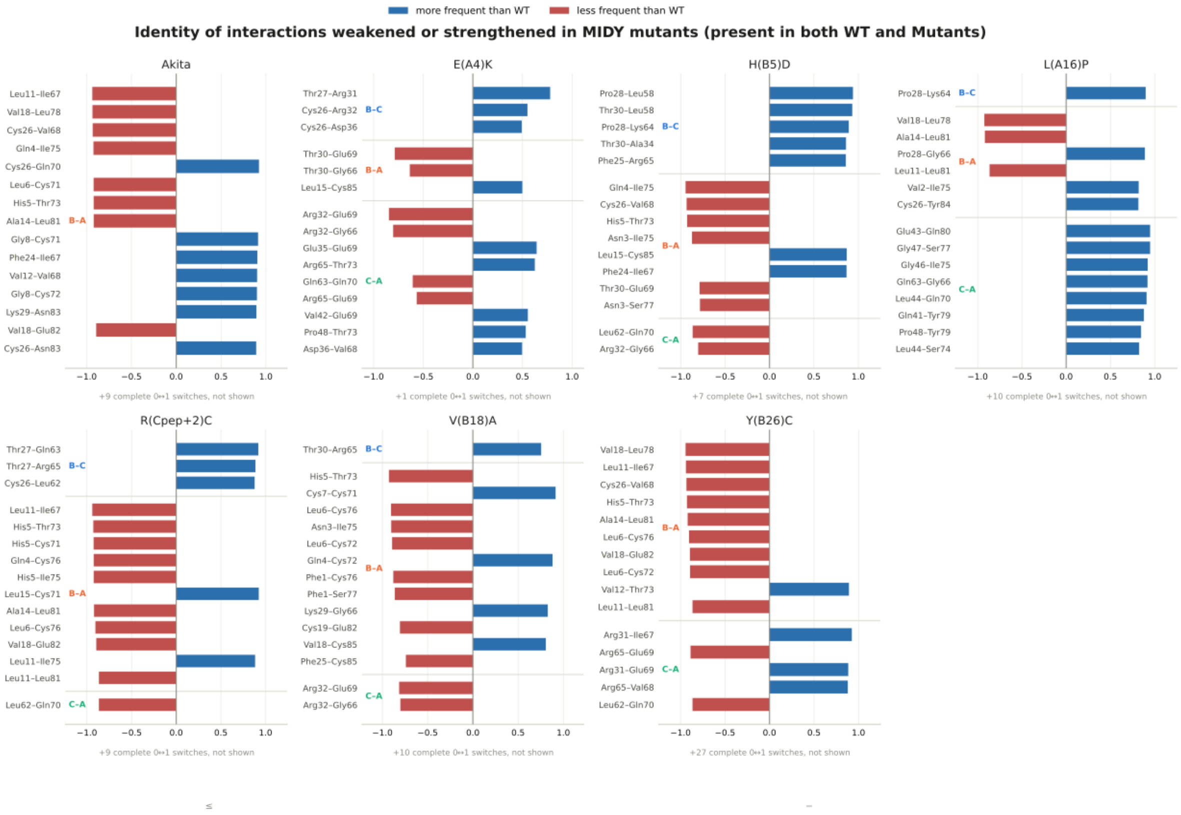


**Figure S2.** Largest graded inter-chain contact changes in each MIDY variant relative to delCys WT. For each variant, the fifteen inter-chain residue pairs whose contact occupancy changes most against the WT reference, grouped by interface and ranked by magnitude within each group. Blue indicates a contact more frequent than in WT, red one less frequent. Pairs that switch completely between the occupied and unoccupied states are excluded from the ranking, since their change is by definition the maximum and they would otherwise fill every place; their number is given beneath each panel. Only pairs reaching 30% raw occupancy in at least one of the two ensembles are compared.

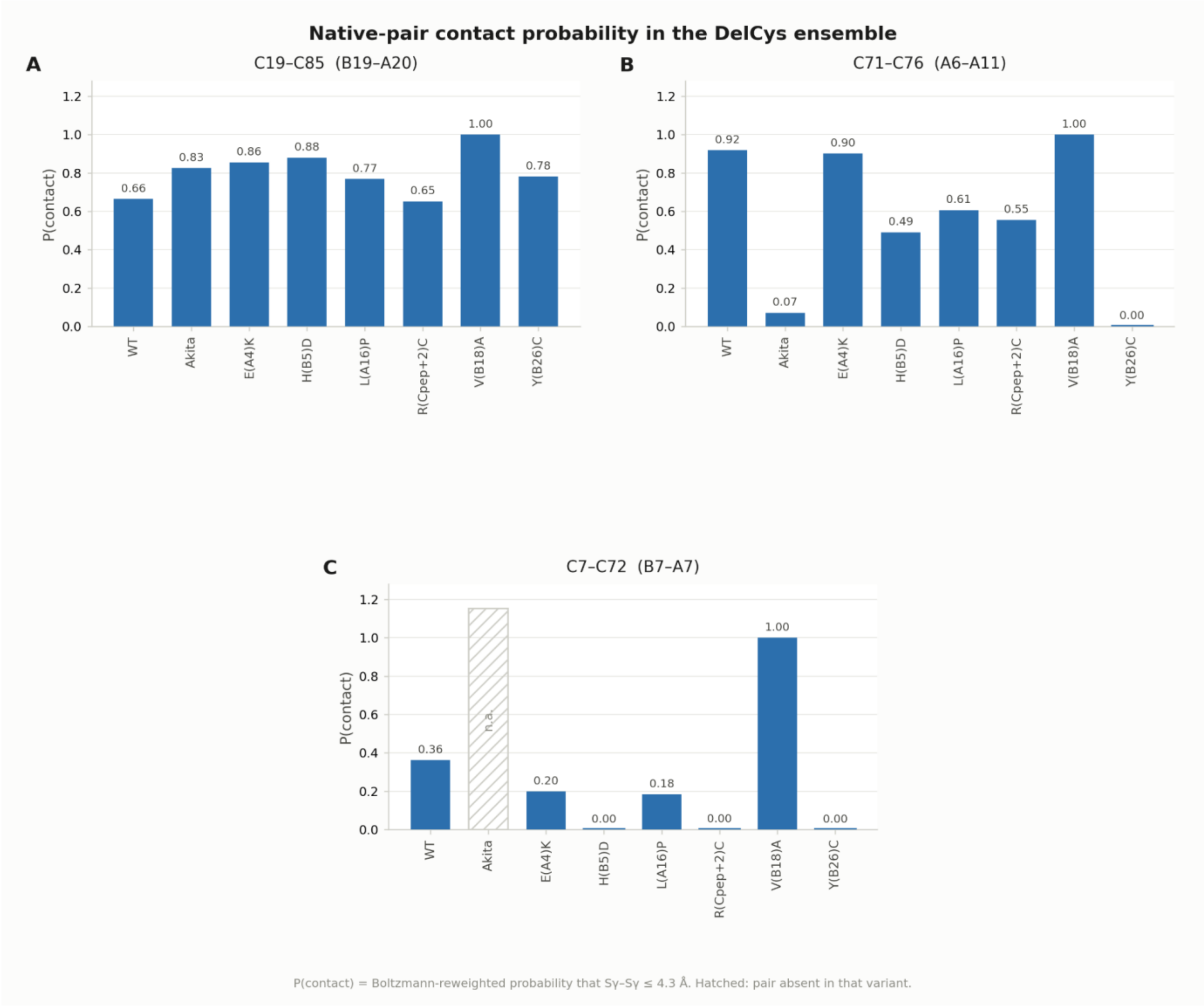


**Figure S3: Native-pair contact probabilities across DelCys variants.** $P(S\gamma–S\gamma \leq 4.5\ Å)$ across all simulated variants for (**A**) the 19–85 (B19–A20) pair, (**B**) the 71–76 (A6–A11) pair, and (**C**) the 7–72 (B7–A7) pair.

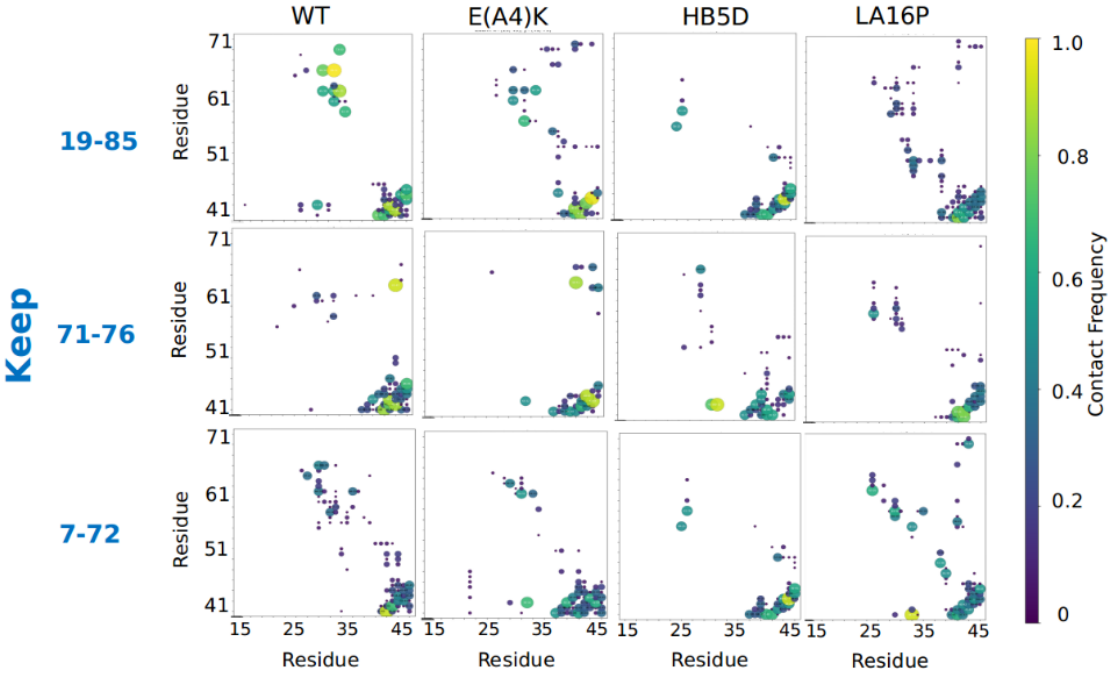


**Figure S4: Keep-condition hydrogen-bond contact maps.** Zoomed maps (residues 15–45 versus 41–75) for WT, E(A4)K, H(B5)D and L(A16)P in the three Keep conditions (rows: Keep19–85, Keep71–76, Keep7–72), computed from the global minimum ensemble in each case.

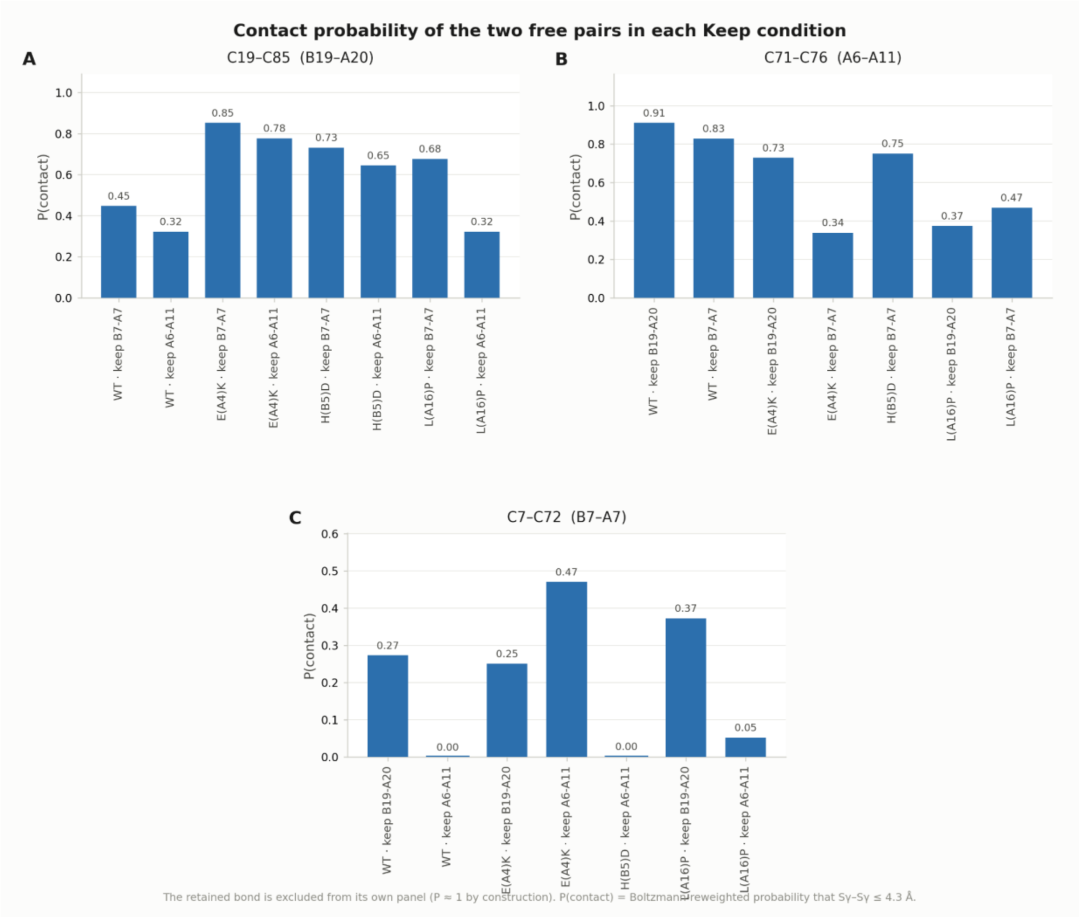


**Figure S5: Keep-condition native-pair contact probabilities.** $P(S\gamma–S\gamma \leq 4.5$ Å) for all three pairs across Keep conditions for WT, E(A4)K, H(B5)D and L(A16)P, confirming maintenance of the retained bond throughout each simulation.

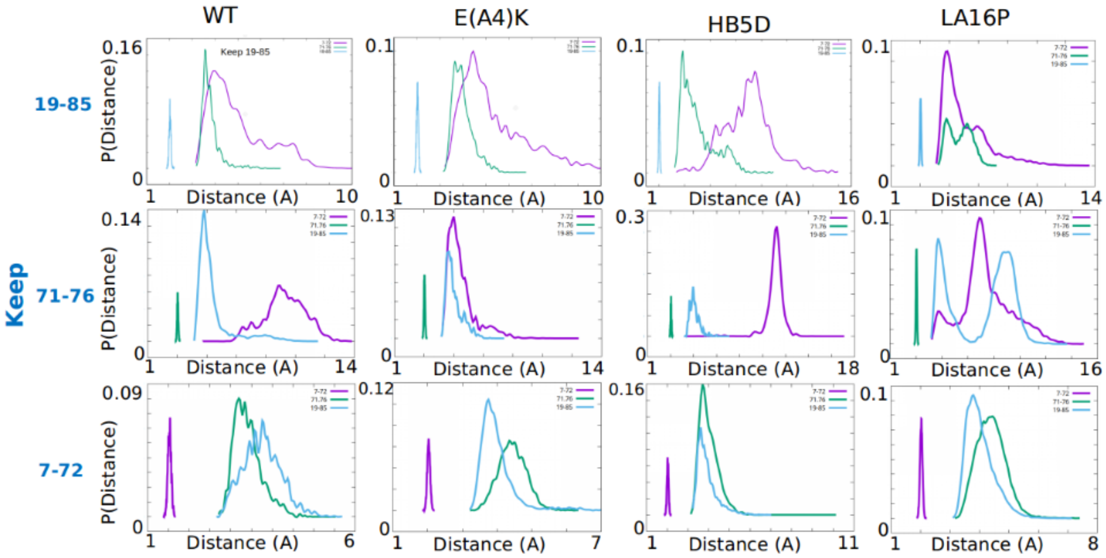


**Figure S6: Keep-condition Sγ–Sγ distance distributions.** P(distance) for all three native pairs in each Keep condition for WT, E(A4)K, H(B5)D, and L(A16)P. The retained bond shows a sharp peak at covalent separation (~2 Å); reduced pairs show broad distributions.

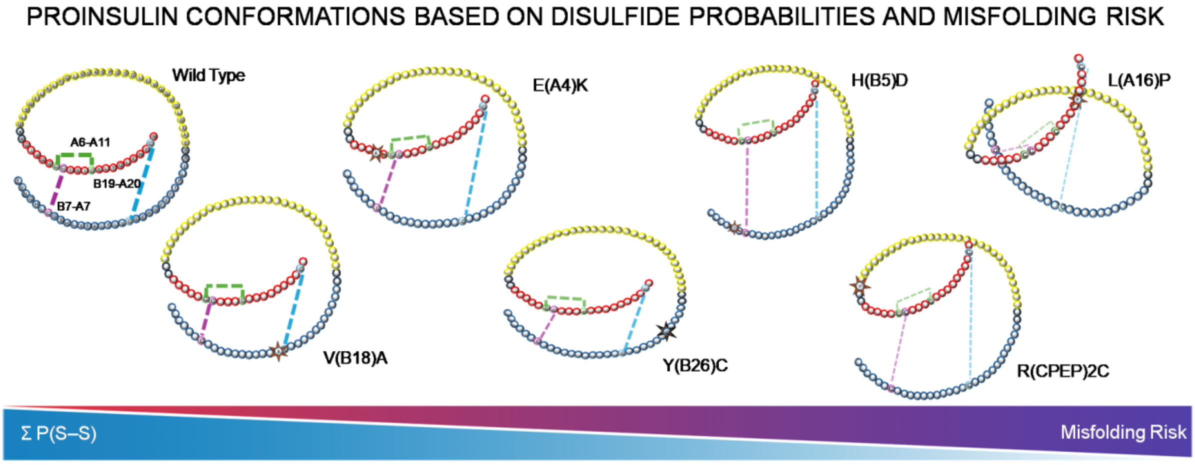


**Figure S7: Schematic summary showing the opposite trends for probability of disulfide bond formation and misfolding risk in WT vs. MIDY mutants.**

**Table S1.** Simulation metrics compared with the cell-based measurements of Haataja et al.[14] P(S–S) values are the Boltzmann-reweighted probabilities from the DelCys ensemble (Figure 5I). Experimental oxidized fractions and secretion values are read from the published figures and are used here only as an ordering. “Rescue” denotes significant restoration of secretion in the lose-A6/A11 background.

| Variant | P(B19–A20) | P(A6–A11) | P(B7–A7) | ΣP(S–S) | DelCys landscape | Ox. frac. [4] | Secr. [4] | Rescue [4] |
|---|---|---|---|---|---|---|---|---|
| WT | 0.66 | 0.92 | 0.36 | 1.94 | broad single basin | ~0.40 | ~90% | — |
| V(B18)A | 1.00 | 1.00 | 1.00 | 3.00 | mild | ~0.14 | ~32%* | trend |
| E(A4)K | 0.86 | 0.90 | 0.20 | 1.96 | 2nd min. 14–15 Å | ~0.13 | low | yes |
| L(A16)P | 0.77 | 0.61 | 0.18 | 1.56 | compact minimum; open region accessible | ~0.04 | lowest | no |
| H(B5)D | 0.88 | 0.49 | 0.00 | 1.37 | broad flat well | ~0.14 | low | yes |
| R(Cpep+2)C | 0.65 | 0.55 | 0.00 | 1.20 | multi-basin; persists With SS | ~0.48† | low | yes |
| Akita [C(A7)Y] | 0.83 | 0.07 | n.a. | 0.90‡ | DelCys ≈ With SS | not studied | — | — |
| Y(B26)C | 0.78 | 0.00 | 0.00 | 0.78 | mild | ~0.15 | low | no |

Ox. frac., oxidized fraction of newly synthesised proinsulin at zero chase; Secr., secretion efficiency; Rescue, significant restoration of secretion in the lose-A6/A11 background. *Significantly above every other MIDY mutant. †Not significantly different from wild-type. ‡Sum over the two native pairs *Akita* retains; the corresponding wild-type sum is 1.58.
